# Exploiting the temporal asymmetry of reversible addiction to suppress kinase inhibitor resistance

**DOI:** 10.64898/2026.12.04.771436

**Authors:** Franco Pradelli, Lucy Hare, Jamie D. Matthews, Roxane Chen, Aiindrila Dhara, Gerardo Enrique Abarca Rios, Jacques Cornwell, G. A. Amos Burke, Suzanne D. Turner, Jeffrey West

**Affiliations:** Integrated Mathematical Oncology Department, H. Lee Moffitt Cancer Center & Research Institute, Tampa, FL, USA; Division of Cellular and Molecular Pathology, Department of Pathology, University of Cambridge, UK; Division of Cancer and Genomic Sciences, University of Birmingham, UK; Department of Paediatric Oncology and Haematology, Birmingham Children’s Hospital, Birmingham, UK; Cancer Research UK Clinical Trials Unit, University of Birmingham, Birmingham, UK; CEITEC, Masaryk University, Brno, Czech Republic

## Abstract

Drug addiction renders malignancies vulnerable to treatment breaks, but a rationale on how such breaks should be designed is lacking. Combining longitudinal experiments in cells derived from Anaplastic Large Cell Lymphoma (ALCL) patient-derived xenografts exposed to Anaplastic Lymphoma Kinase (ALK) inhibitors with mathematical models quantified the gradual, reversible evolution of resistance and addiction to kinase inhibitors. We show that the relative time scale at which addiction and resistance are acquired and lost is key to designing therapeutic strategies that maximize response by maintaining addiction. There exists a striking temporal asymmetry: drug sensitivity recovered five times faster upon treatment withdrawal than resistance developed during drug exposure. This asymmetry favors intermittent treatment schedules with short drug breaks, a prediction subsequently validated experimentally. Extending these findings to long-term treatment simulations, we demonstrate that short treatment breaks in both intermittent and adaptive therapy can exploit addiction to induce stable population decrease.

**Statement of significance:** The onset of resistance/addiction to kinase inhibitors is reversible via treatment breaks and is five times slower than resensitization off therapy. The timing and frequency of treatment breaks is understudied. Asymmetrical resistance and resensitization favors schedules with shorter treatment breaks, which naturally emerge under personalized adaptive dosing for ALK+ ALCL.

## Introduction

Anticancer treatment imposes a strong evolutionary pressure on tumor cell populations, promoting adaptive changes that can ultimately lead to resistance and treatment failure. This challenge is particularly evident with targeted tyrosine kinase inhibitors (TKIs), for which acquired resistance frequently follows an initial positive therapeutic response (1,2). Consequently, considerable effort has focused on the characterization of targetable molecular mechanisms underlying this resistance (3–5). Furthermore, it has been demonstrated that changes in dose and treatment schedules alter the selective pressures experienced by malignant cell populations and can influence the trajectory and rate of resistance evolution (6–8).

Anaplastic large cell lymphoma (ALCL) provides a compelling setting in which to investigate these dynamics (9). Pediatric ALCL is predominantly anaplastic lymphoma kinase-positive (ALK+); malignant cell growth is driven by a hyperactive fusion protein called Nucleophosmin1-ALK (NPM1-ALK), the product of a chromosomal translocation (t(2;5)(p23;q35)). NPM1-ALK is directly targetable with ALK inhibitors (ALKi), which have seen steady development in recent decades (10–13).

ALKis are increasingly used for the treatment of pediatric ALK+ ALCL as continuous monotherapies in the refractory/relapsed (R/R) setting (14–16); the ALKis crizotinib, alectinib and brigatinib have shown overall response rates of 90% (NCT00939770), 80% (UMIN000016991), and 100% (NCT04925609) respectively. Crizotinib has also been investigated in the frontline setting in combination with multi-agent chemotherapy (NCT01979536) (17). However, the development of resistance (4), unexpected side effects when used in combination with chemotherapy (17,18), and recurrence after treatment discontinuation (19), make the effective administration of ALKi an unsolved clinical problem (15,16).

ALKi resistance in ALCL can come at a significant cost whereby cellular addiction to therapy, manifesting as a sudden collapse of the malignant cell population, occurs upon drug withdrawal. ALKi addiction has been observed in preclinical models, with the proposed mechanism being increased NPM1-ALK expression and subsequent STAT1 activation that restores viability under treatment, but is toxic upon ALKi discontinuation (20,21). Addiction has also been reported in other settings, e.g., following inhibition of the BRAF/MEK pathway in colorectal cancer (22) and melanoma (23).

Therapeutic addiction to targeted therapies can potentially be exploited through treatment holidays (24), but their relative spacing and length have received little attention. Previous investigations suggested that TKI intermittent therapy (IT) can prolong tumor control (20,21,25). However, they typically employ equally spaced ITs (e.g. 1 week on, 1 week off), a strategy that did not prove successful in the clinic (26). This discrepancy likely reflects two limitations. First, the space of possible intermittent schedules is large, so tested schedules could be suboptimal. Second, fixed schedules are agnostic to the evolutionary dynamics of resistance and addiction, which may vary across tumors and patients.

Consistent with this view, strategies based on quantitative characterization and adaptation to evolving malignancies have proven more effective in delaying resistance. In adaptive therapy (AT), treatment holidays are administered dynamically following a longitudinal biomarker (6). This strategy achieved promising clinical results in castration-resistant prostate cancer (27–29), motivating investigations of other solid tumors (30). The rationale is a hypothesized cost of resistance, whereby resistant cells are competitively disadvantaged in the absence of therapy (31,32). ALK+ ALCL particularly lends itself to AT as the cost of resistance takes the form of therapeutic addiction. Furthermore, real-time PCR for ALK fusion transcripts provides a clinically established means for longitudinal monitoring of minimal residual disease (MRD) (33–35). Identifying the most promising AT strategy requires precise quantification of the evolutionary dynamics underlying addiction and resistance, which likely determine the benefit of treatment holidays.

Mathematical modeling is well suited to this task. By integrating longitudinal measurements of tumor response, models can quantify key determinants of the underlying evolutionary process, and extend the space of testable treatment schedules beyond those that can be experimentally assessed (8,36). Mathematical modeling provided the conceptual foundation of AT, and has previously been used to investigate addiction and resistance in other malignancies (24,37). However, the relative time scale at which addiction and resistance are acquired and lost constrains therapeutic scheduling in ways that remain underexplored.

Here, we combine longitudinal experiments in cells derived from ALCL patient-derived xenografts (PDXs) (Fig. 1) with mathematical modeling (Fig. 2) to quantify these evolutionary time scales and determine their consequences for treatment scheduling. We measured the growth rate and the dose-response curves (DRCs) throughout the acquisition of resistance to ALK inhibition and during subsequent drug withdrawal, enabling us to characterize the emergence and reversibility of resistance and drug addiction. We identify a pronounced asymmetry between the time scales of resistance acquisition and resensitization, and show mathematically that this mismatch explains why only a restricted subset of intermittent schedules successfully exploits drug addiction (Fig. 3). We experimentally validate our model (Fig. 4), and use simulations to compare the putative long-term effect of different therapeutic strategies (Fig. 5). Overall, our data suggest that the evolutionary response to ALKi administration provides a rationale for adaptive ALKi therapy in ALCL, converting drug addiction from a biological consequence of resistance into a therapeutically exploitable vulnerability.

**Figure 1.**
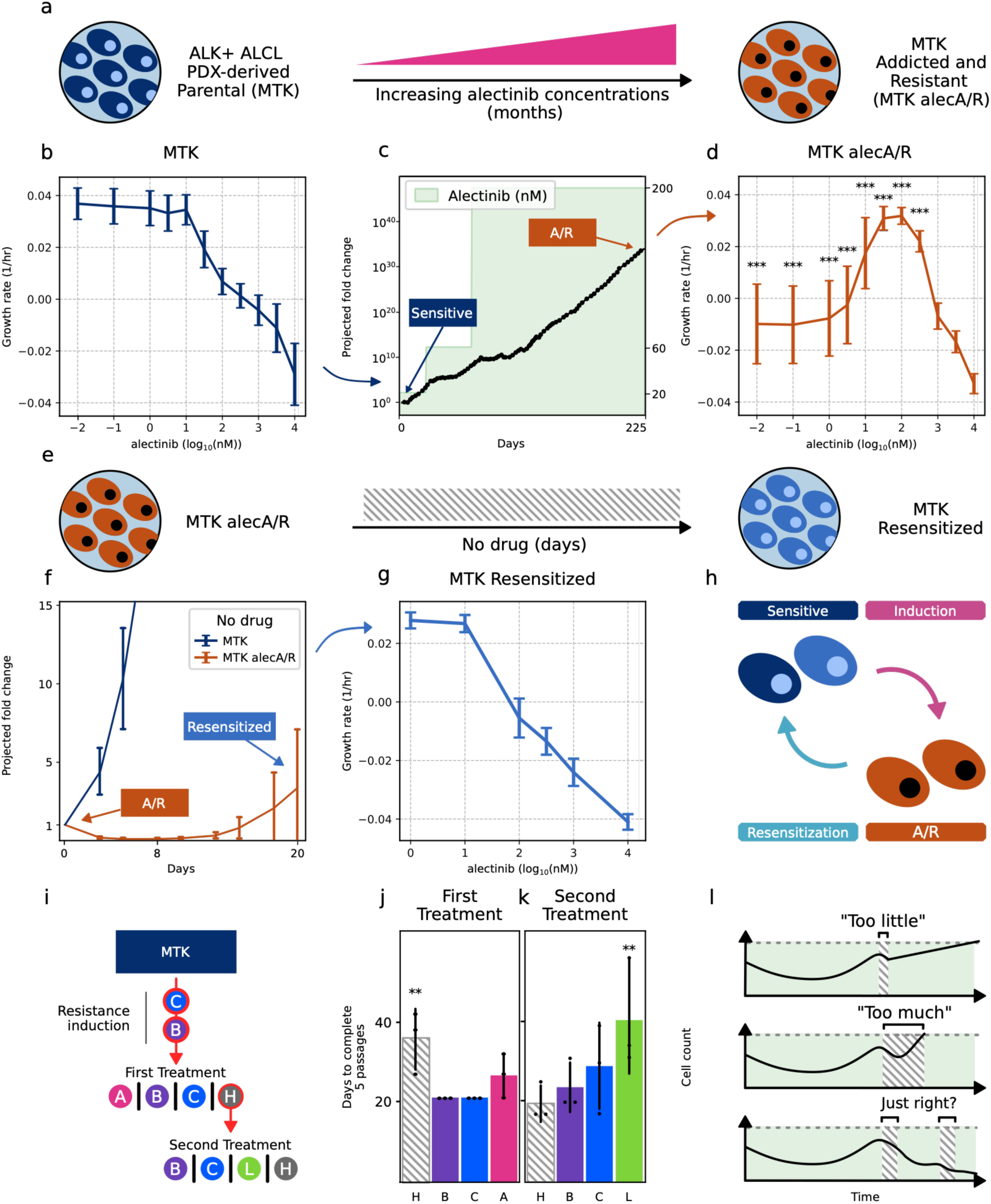
The evolution of resistance to ALKi gradually and reversibly induces addiction in ALK+ ALCL. **a)** Graphical summary of the experiment conducted to generate MTK alecA/R cell lines. **b and d)** Alectinib DRC for sensitive MTK cells (b, n=4) and MTK alecA/R (d, n=4). Stars represent significance compared to MTK (unpaired Student’s t-tests, ***p<0.001). **c)** Projected cell count fold change (from initial seeding density) of MTK cells exposed to increasing concentrations of alectinib (20-200 nM), until the generation of MTK alecA/R. **e)** Graphical summary of the experiment conducted to resensitize MTK alecA/R cells to alectinib. **f)** Projected cell count fold change (from the initial seeding density) over 20 days of MTK and MTK alecA/R cells, both exposed to vehicle (DMSO 0.1%, n=3). **g)** Alectinib DRC of resensitized MTK cells at day 15 (n=3). **h)** Graphical summary showing that addiction can be induced and reversed in ALK+ ALCL. **i)** Graphical summary of the treatment schedule used in the experiments shown in j and k. In the first stage, MTK cells were generated to be resistant to crizotinib (C) and brigatinib (B) and were then treated with either alectinib (A), B, C, or a drug holiday (H); in the second stage, cells that had experienced a drug H were rechallenged with B, C, lorlatinib (L), or a continuing H. **j and k)** For the experiment summarized in i, mean time (days +/- SD) for cells to complete 5 cellular passages during the first (j, n=3) and second (k, n=3) treatment. One cellular passage was defined as cells reaching confluency (>1x10^6^ cells/mL), being re-seeded at 0.3x10^6^ cells/mL, and then re-growing to confluency again. Stars represent significance (one-way ANOVA with Dunnett’s multiple comparisons test, **p<0.01). **l)** Schematic showing the objective of the study: how to space treatment breaks to leverage addiction in ALKi-addicted ALCL. The green shaded areas represent time on drug, and the hatched areas represent time off drug. DRCs (b, d, g) were measured after 48 hours using Cell Titer-Blue® Cell Viability Assay. Projected fold change was determined via counting every 48-96 hours following Trypan Blue exclusion. On reaching confluency (>1x10^6^ cells/mL) or sparsity (<0.3x10^6^ cells/mL), cells were re-seeded at 0.3x10^6^ cells/mL. “n” is the number of biological replicates, each conducted in technical triplicate.

**Figure 2.**
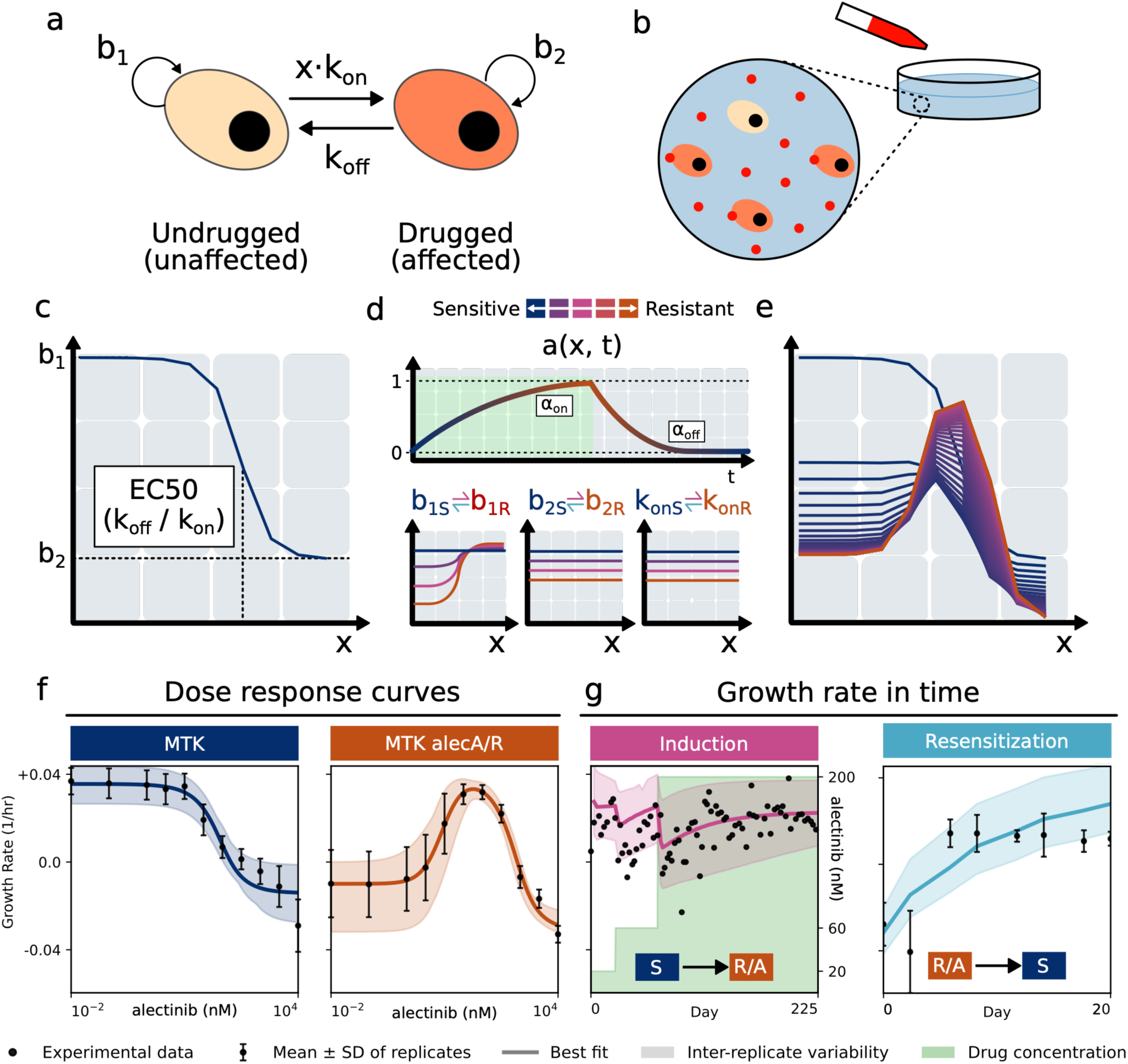
A mathematical model recapitulates the evolution of ALKi resistance and addiction in ALK+ ALCL. **a)** Schematic of the model simulating the effect of therapy with two compartments: undrugged and drugged cells. b1 is the growth rate of undrugged cells, and b2 the growth rate of drugged cells. x represents the drug concentration (alectinib), and kon / koff represent the transition rates between the two states. **b)** The model assumes that the proportion of cells in contact with the drug is proportional to the drug concentration (x*kon), representing drug exposure following the LMA. **c)** The dose-response curve (DRC) of the model is monotonic, following the observed behavior of the sensitive MTK cells *in vitro*. **d)** To take into account the evolution of the DRC, we introduced a variable a(x, t) (adaptation) following a saturating dynamic when the drug is on, returning to 0 when the drug is off. Each parameter of the model followed the dynamics dictated by the adaptation variable: b1 becomes progressively more sigmoidal, accounting for the evolution of addiction; kon progressively reduces, accounting for the evolution of resistance; b2 progressively reduces, accounting for the observed reduction of viability for the high dose concentration (see e). **e)** The adapted model allows the simulation of a smooth transition between the parental sensitive monotonic DRCs and the resistant non-monotonic DRCs observed in ALK+ ALCL cells *in vitro*. **f)** Comparison of the model with the alectinib DRCs measured for MTK cells *in vitro* (Fig. 1b, d). **g)** Comparison of the model with the measured growth rate for MTK cells over time during alectinib resistance induction (Fig. 1c), and subsequent resensitization (Fig. 1f) *in vitro*.

**Figure 3.**
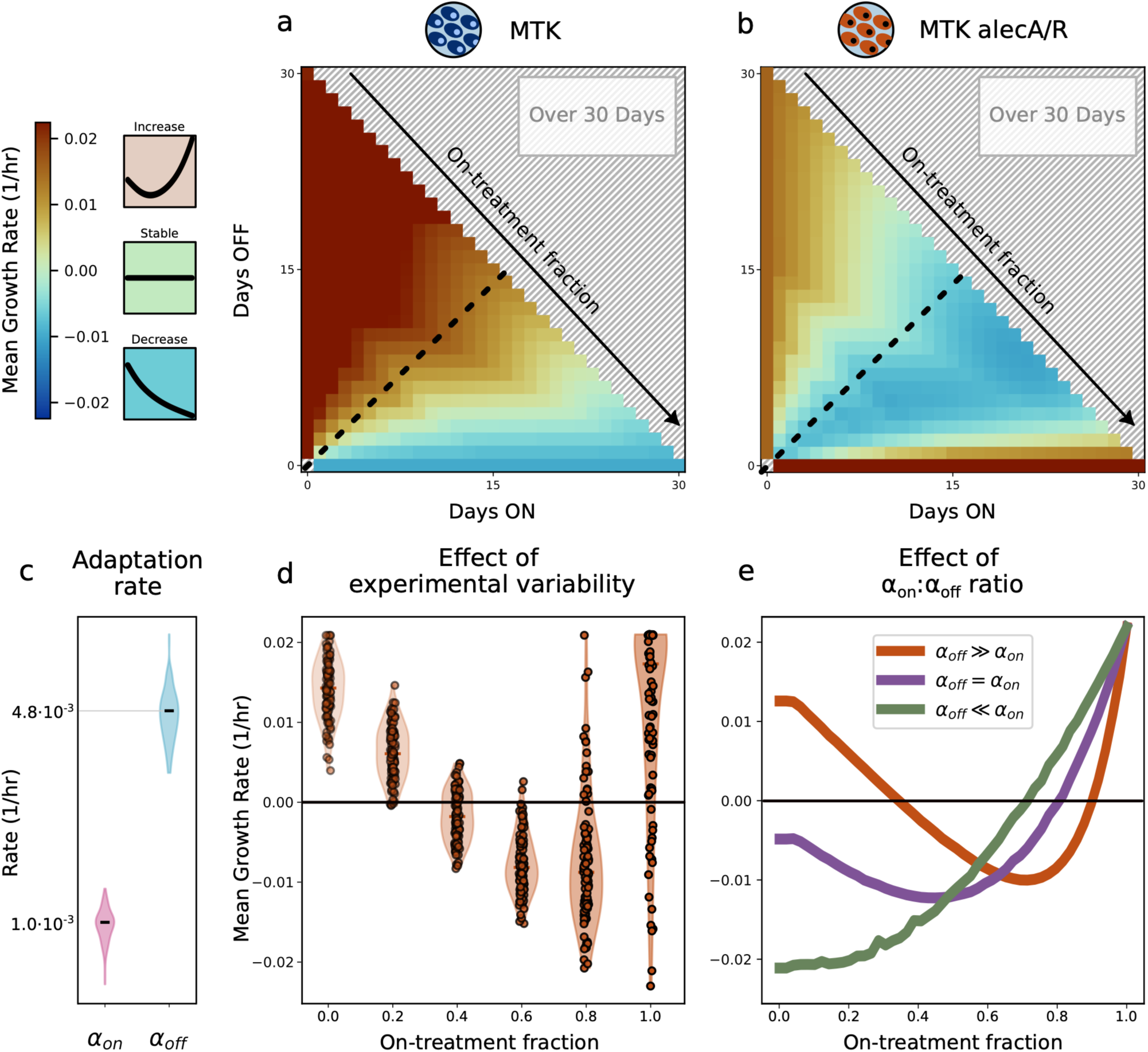
The mismatch between induction and resensitization rate predicts the benefit of short ALK inhibitor treatment breaks for ALK+ ALCL. a-b) Matrices demonstrating the simulated mean growth rate over 30 days of sensitive MTK cells (a) and MTK alecA/R cells (b), for multiple intermittent alectinib treatment regimens. The dashed line represents equally spaced intermittent therapies (0.5 OTF). A positive average growth rate corresponds to a net increase in the cell population, while a negative average growth rate indicates a decreasing cell population over 30 days (legend on the left). Increasing OTF is always preferred at the beginning, with continuous treatment leading to the lowest growth rate for sensitive parental MTK cells. However, the development of the A/R phenotype makes intermittent therapies more effective in reducing proliferation. **c)** The estimated distribution of the rate of resistance induction (ɑ_on_) and resensitization (ɑ_off_) shows a strong asymmetry, with the latter being 4.8 times higher than the former. **d)** Mean growth rate of MTK alecA/R cells treated with intermittent alectinib regimens with varying OTF, showing a minimum at 0.8. **e)** Simulations demonstrate that the postulated benefit of intermittent alectinib treatment depends on the ɑ_on_:ɑ_off_ ratio. For MTK cells, ɑ_off_ >> ɑ_on_ and therefore the best intermittent ALKi treatment strategies are those with high ON-treatment fraction. The opposite happens if ɑ_off_ << ɑ_on_, while evenly spaced intermittent strategies are postulated to be optimal when the two are equal.

**Figure 4.**
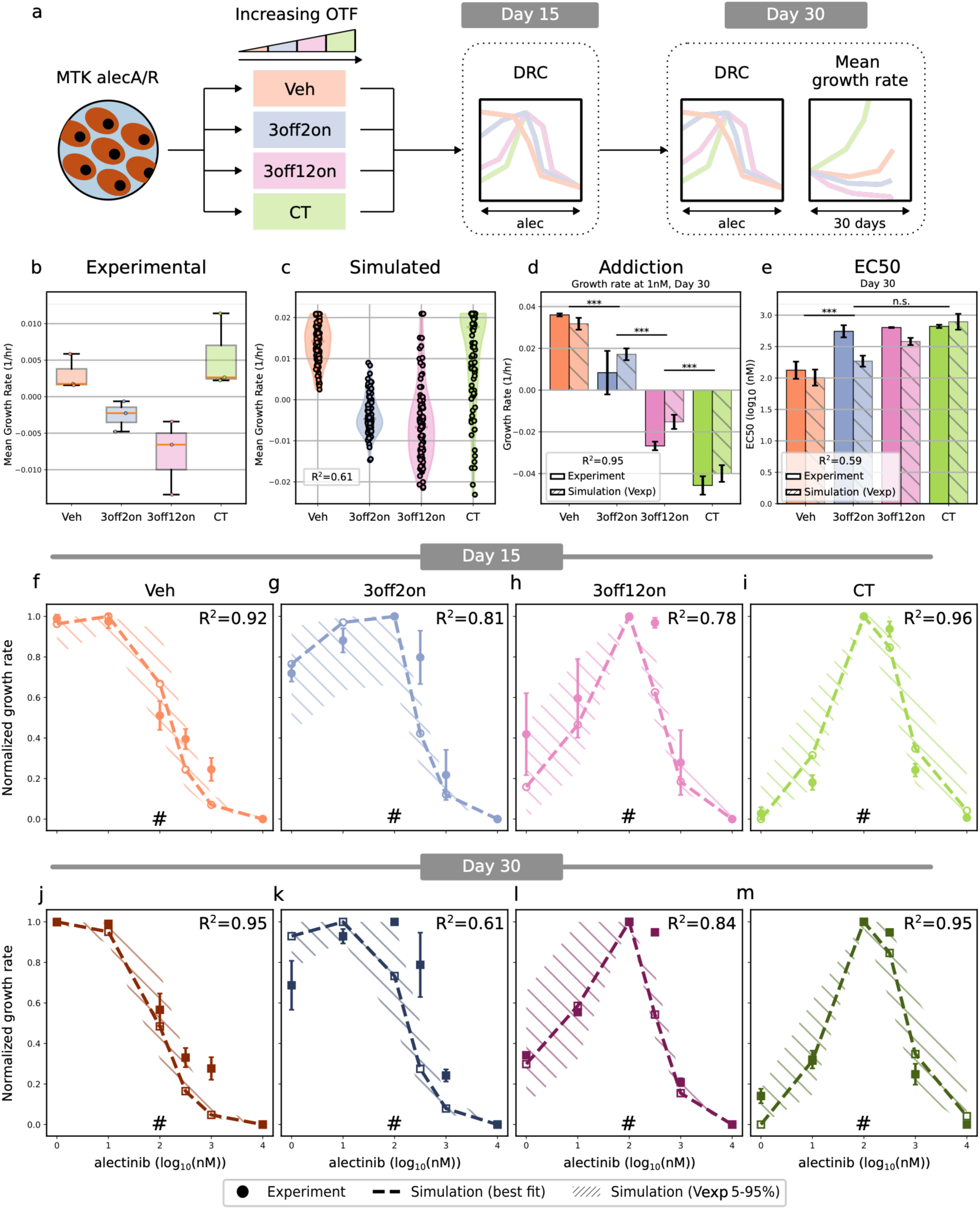
Short intermittent breaks better capitalize on ALKi addiction for ALK+ ALCL cells. **a)** Graphical summary of the experiment: MTK alecA/R cells were treated with one of 4 conditions: continuous vehicle (Veh), intermittent 3 days vehicle/2 days 200nM alectinib (3off2on), intermittent 3 days vehicle/12 days 200nM alectinib (3off12on), and continuous (CT) 200nM alectinib. Cell viability was determined every 48-72 hours via cell counting following Trypan Blue exclusion. Cells were then seeded into fresh drug- or vehicle-containing media. On reaching confluency (>1×10^6^ cells/mL) or sparsity (<0.3×10^6^ cells/mL), cells were re-seeded at 0.3x10^6^ cells/mL. At days 15 and 30, to complete experimental DRCs, cell viability was determined after 48 hours of incubation with alectinib using Cell Titer-Blue® Cell Viability Assay. The experiments were conducted in biological triplicate (n=3). **b, c)** Experimental (b) and mathematically predicted (c) mean growth rates over 30 days for MTK alecA/R cells treated with the 4 conditions described in (a). **d)** Bar chart depicting the growth rate (over 48 hours) at day 30 with a low alectinib concentration (1nM), indicating the degree of addiction. **e)** Bar chart depicting the max EC50 (for non-monotonic DRCs) at day 30, indicating resistance. **f-m)** Actual experimental and mathematically predicted alectinib DRCs (normalized growth rate, see Supplementary Fig. S5 for non-normalized comparison) for MTK alecA/R cells treated with the 4 conditions described in (a) at days 15 (f-i), and 30 (j-m). The hash (#) indicates that the condition has not been used for calibration. R^2^ are computed between mean experimental value and best fit. Stars indicate significance (***p_adj_<0.001) assessed through a Tukey-Kramer test.

**Figure 5.**
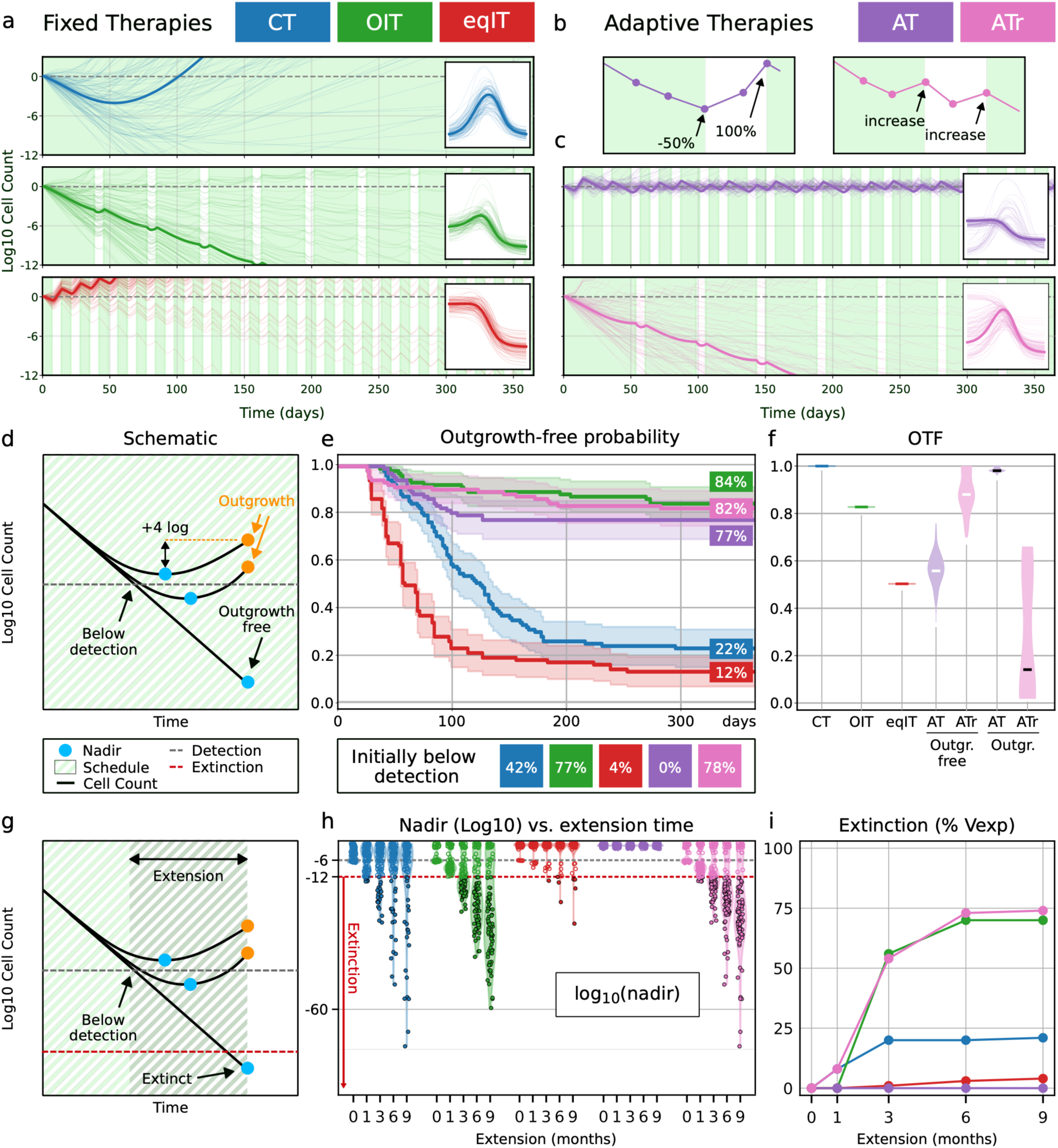
Adaptive therapies as a mechanism to optimally exploit ALKi addiction in ALK+ ALCL. Each therapy has been simulated on a virtual cohort of 100 experiments (Vexp) on sensitive MTK. **a)** Simulated cell counts of ALCL cells treated with three fixed therapeutic schedules (CT, OIT, eqIT) over 1 year. **b)** Schematic of the two adaptive therapies: AT switches ALKi off when there is a 50% drop, and restarts treatment when the initial cell count is reached or passed; ATr switches between on and off when an increase is observed. **c)** Simulated cell counts for AT and ATr over 1 year. **Insets** in **a** and **c** represent the DRCs after 1 year simulated for each trajectory. **d)** Schematic explaining how outgrowth is computed; importantly, a trajectory initially below detection can outgrow at a later time. **e)** Outgrowth-free probability over 1 year (solid line: median; shade: 95% CI). Below, the percentage of virtual experiments hitting the detection threshold is reported. **f)** Distribution of OTFs for each therapeutic strategy. Each fixed therapy has a single OTF by definition; adaptive therapies have been stratified by outgrowth (Outgr.). **g)** Schematic representing how simulations were classified as ‘extinct’ (or not) when treatment was extended beyond the detection limit. **h)** Nadir of each simulation (log10) when each therapeutic strategy was extended beyond the detection limit for 0, 1, 3, 6, or 9 months. **i)** Percentage of simulations achieving extinction when therapy is extended between 0 and 9 months.

## Results

### Evolution of resistance to ALKi induces drug addiction in ALK+ ALCL

To study the development of resistance to ALKi in ALK+ ALCL, we employed PDX-derived early passage cell lines representative of high-risk R/R central nervous system-positive pediatric ALK+ ALCL (38). Resistance was induced via gradual exposure to increasing concentrations of alectinib *in vitro* over many months (Fig. 1a), after which the DRC exhibited a drastic change from a monotonic to a bell-shaped curve (Fig. 1b-d). This is a classic sign of TKI-induced addiction, defined as a significant reduction of viability (or reduced growth rate) of TKI-resistant cells upon drug withdrawal. Viability was poor when alectinib-addicted/resistant MTK cells (MTK alecA/R) were exposed to high (>1000nM) or low (<3.16nM) concentrations of alectinib, whereas viability was higher following exposure to intermediate alectinib concentrations (10-316nM) similar to those which the cells had become resistant to, and were routinely cultured with, to maintain resistance (200nM). For example, MTK alecA/R cells showed a consistent decline in growth over 72 hours when cultured in media that did not contain alectinib, in contrast to parental MTK cells (p<0.001) (Supplementary Fig. S1a, S1e). MTK alecA/R displayed sustained growth over 72 hours when exposed to media containing 200nM alectinib, while sensitive MTK proliferation was limited (p<0.001) (Supplementary Fig. S1b, S1e). Accordingly, the alectinib effective dose at reducing viability of 50% (EC50) for the ALKi sensitive MTK cells was 31.8nM, but both 8.51nM and 407nM for the MTK alecA/R cells (Fig. 1d). Similar results were observed for different PDX-derived cell lines exposed to other ALKis (brigatinib, crizotinib), suggesting that addiction in ALCL consistently occurs for different ALKis (Supplementary Fig. S1c-d, S1f).

### Drug-induced addiction is transient and reversible in ALK+ ALCL

To further characterize ALKi addiction in ALCL, we cultured MTK alecA/R cells in drug-free media for 20 days (Fig. 1e). This led to a marked reduction in cell viability over the first 8 days. However, resumption of exponential growth over the next 12 days indicated the loss of addiction (Fig. 1f). After 15 days, the DRC reverted to a monotonic shape, confirming that ALKi addiction and resistance are reversible (Fig. 1g, h).

This reversibility makes addiction exploitable in a limited temporal window. To test this hypothesis, MTK cells were treated with crizotinib (100nM) followed by brigatinib (10nM) until resistant to both ALKis. These cells were then exposed to several options for the first ongoing treatment decision: further crizotinib (C, 100nM) or brigatinib (B, 10nM), exposure to a different ALKi (alectinib, A, 31.6nM), or discontinuation of drug (Holiday (H); DMSO 0.1%) (Fig. 1i, Supplementary Fig. S2a). ALKi concentrations were chosen that produce the same magnitude of inhibitory effect on ALKi-sensitive MTK cells. Following the initial induction of resistance, the most effective approach to decrease viability was a drug holiday (H), where the time to complete five cellular passages was 14.8 days longer (70%; see Methods) compared to cells treated with ongoing continuous crizotinib or brigatinib (p<0.01) (Fig. 1j, Supplementary Fig. S2b). There was no significant difference in growth rate between cells exposed to the previously unseen ALKi (alectinib) and ongoing culture in the presence of crizotinib or brigatinib, suggesting cross-resistance.

Subsequently, the cells that had completed a drug holiday were exposed to one of four second treatment conditions: an ongoing drug holiday (vehicle control, DMSO 0.1%), ALKis to which they had previously been exposed (crizotinib (C), 100nM, or brigatinib (B), 10nM), or an alternative ALKi (lorlatinib (L), 1nM) (Fig. 1i). At this stage an ongoing drug holiday was the least effective approach to decreasing cell viability; the time to complete five cellular passages was 4 (ns), 9.33 (ns), and 20.7 (p<0.01) days longer for brigatinib, crizotinib or lorlatinib respectively (Fig. 1k, Supplementary Fig. S2c).

Similar adaptation patterns were observed in heterogeneous cell cultures (Supplementary Fig. S3a, b). Exposing a 1:1 co-culture of crizotinib-addicted/resistant MTK (MTK crizA/R) and sensitive MTK cells to either continuous crizotinib (100nM) or vehicle over 40 days showed gradual adaptation to both conditions, suggesting dominance of the fittest population under each evolutionary pressure (Supplementary Fig. S3b). Furthermore, exposing the co-culture to three weeks of continuous crizotinib followed by drug withdrawal (media wash-out) led to a temporary decline in cell viability (Supplementary Fig. S3b), mirroring the observations of homogeneous cell cultures (Fig. 1f, j, k).

Overall, these data confirm the reversibility of ALKi addiction, demonstrating that the decrease in growth rate associated with ALKi resistance in a drug-free environment is pronounced but temporary. Therefore, the exploitation of ALKi addiction requires careful planning of treatment breaks (Fig. 1l).

### Quantifying the evolution of ALKi resistance and addiction

A mathematical model was developed to quantify the evolution of alectinib resistance and resensitization in ALCL (Fig. 2, Methods). We extended a model based on the law of mass action (LMA), which implies that drug exposure is a probabilistic process dependent upon drug concentration (39,40). At any given time, each cell interacts with the drug with a probability that rises with increasing drug concentration (x*kon, Fig. 2a-b), resulting in two possible states: drugged (interacting), and undrugged (not interacting). Drugged cells experience the drug-inhibitory effect, reducing their net growth rate. The model reproduces a sigmoidal, monotonic DRC suitable to fit data generated by biological drug sensitivity assays (Fig. 2c).

Notoriously, this model cannot reproduce non-monotonic DRCs (40). To account for the evolution of addiction, we introduced drug-induced evolution to the model parameters which allowed for the gradual transition from a monotonic (sensitive) to a non-monotonic (addicted/resistant) DRC (Fig. 2d-e). As resistance evolves, the growth rate of undrugged cells progresses toward a monotonically-increasing Hill shape, accounting for the evolution of addiction (Fig. 2d, Methods). Simultaneously, drug sensitivity decreases, accounting for the evolution of resistance, and the maximum drug efficacy increases (Fig. 2d). Upon calibration, the extended LMA model (ELMA) accurately described the DRC dynamics observed for alectinib-treated MTK cells (Fig. 2f-g), showing an optimal fit with the experimental DRCs (R^2^ = 0.88, Fig. 2f, Supplementary Fig. S4), and a gradual asymptotic adaptation between sensitive and resistant addicted states (Fig. 2g).

### The resistance-resensitization ratio determines the length and timing of treatment breaks

The mathematical model enabled virtual exploration of all possible IT schedules over 30 days, demonstrating that treatment breaks become increasingly beneficial as resistance evolves (Fig. 3a-b). For each simulated therapy, we employed 200nM alectinib for on-treatment periods and 0nM for treatment holidays. To compare therapeutic strategies, we used the calibrated model to simulate the trajectory of the total cell count (undrugged + drugged) over 30 days under each strategy, and derived the mean growth rate under each intermittent protocol during the entire trajectory. The diagonal of the matrix (dashed line) represents all therapies where the on-treatment fraction (OTF) is 50% (e.g., 7 days on/7 days off, 14 days on/14 days off, etc.), while all schedules with 0 days off or 0 days on correspond to continuous or no therapy, respectively. Continuous therapy (CT) corresponds with lower growth rates of parental cells (Fig. 3a), while different ITs outperform CT in decreasing survival of addicted/resistant cells (Fig. 3b).

Critically, not all ITs provide the same benefit, with shorter holidays (high OTF) showing the greatest potential for minimizing resistant cells (Fig. 3b). Most therapies with negative growth rates fall below the diagonal, indicating that addiction can only be exploited in a narrow time frame. This effect is caused by the strong mismatch between the resistance induction rate (ɑ_on_) and the resensitization rate (ɑ_off_). Model calibration estimated the resensitization rate to be 4.8 times higher than the resistance induction rate (Fig. 3c, Supplementary Table S1), which results in fast regrowth during treatment breaks after the initial decline due to drug addiction.

Accounting for experimental noise did not change this prediction (Fig. 3d). Using the estimated variability of the model parameters, we generated a sample of 100 virtual experiments (Vexp) and tested therapeutic strategies with increasing OTF. Consistent with the heatmaps, progressively shorter treatment breaks resulted in a lower mean growth rate (Fig. 3d).

The ratio between the resensitization and induction rates determines the predicted benefit of treatment holidays of different lengths. The mean growth rate of the resistant cells over 30 days (Fig. 3e) for increasing fraction of time on therapy was simulated for three different scenarios: ɑ_off_ slower than ɑ_on_ (5 times less), equal to ɑ_on_, and greater than ɑ_on_ (5 times more, as we estimated). This confirmed that a faster resensitization rate consistently correlates with the benefit of short treatment breaks, with longer breaks progressively favored for increasing ɑ_on_:ɑ_off_ ratios.

### Experimental observations validate the effectiveness of mathematically-predicted intermittent drug exposure

The ELMA model recapitulates the evolution of resistance to alectinib for MTK cells (Fig. 2) and predicts an increasing benefit for high-OTF ITs upon the evolution of resistance and addiction (Fig. 3). Therefore, validation experiments were performed to assess the model’s performance in predicting unseen data, and to confirm dosing schedules that maintain addiction while minimizing resistance. Using MTK alecA/R cells, we assessed four therapeutic strategies over 30 days: ongoing continuous ALKi (alectinib, 200nM) treatment (CT), a continuous drug holiday (DMSO 0.1%), an IT with a lower OTF (3 days vehicle, 2 days alectinib 200nM), and an IT with a higher OTF (3 days vehicle, 12 days alectinib 200nM). For each condition, we measured the DRC at two time points (days 15 and 30) and the mean growth rate over 30 days (Fig. 4a). We then compared these experimental outcomes with the predictions of the model, pre-calibrated with our earlier data (Fig. 4b-m, Supplementary Fig. S5).

The experiments confirmed the model’s predictions (R^2^=0.61), with the higher OTF IT resulting in the lowest mean growth rate compared to any other treatment (Fig. 4b, c). MTK alecA/R displayed a high growth rate under CT (Fig. 4b, c), consistent with their resistance to therapy. The growth rate following exposure to vehicle alone was only slightly lower (Fig. 4b, ns) due to drug resensitization following an initial population collapse. The low-OTF IT (3off/2on) resulted in decreased survival compared to CT or vehicle alone (Fig. 4b), in agreement with the model’s prediction (Fig. 4c). Moreover, the high-OTF IT (3off/12on) reached the lowest mean growth rate (-7.8 ± 5.1 ᐧ 10^-3^ 1/hr), which resulted in an almost 3 times lower growth rate than the alternative IT (-2.6 ± 2.1 ᐧ 10^-3^ 1/hr).

Model simulations suggested that high-OTF therapies should be superior at maintaining addiction (Fig. 3). We confirmed this prediction by measuring the growth rate at the end of each treatment following exposure to a low concentration of alectinib (1nM), and comparing it to model predictions (Fig. 4d, R^2^=0.95). Cells treated with a high-OTF were significantly more addicted than cells treated at a low-OTF (p_adj_<0.001), with an addiction level closer to cells exposed to CT. This difference is also reflected in the dynamics of the DRCs. While both intermittent strategies maintained a non-monotonic DRC (Fig. 4g, h, k, l), the low-OTF IT resulted in a progressive increase in growth rate over time for low drug concentrations (Fig. 4g, k), indicating sub-optimal exploitation of addiction. Conversely, the high-OTF IT maintained a persistent bell-shaped DRC throughout the 30 days of treatment, maintaining and exploiting the addicted state (Fig. 4h, l).

Excellent agreement between the model’s predictions and experimental observations corroborates the hypothesis that ALKi-addiction and resistance evolve together in ALK+ ALCL (Fig. 4d-m). Simulations and experimental data show that a higher OTF not only results in increased addiction, but also in a higher EC50 (Fig. 4e, R^2^=0.59). Simulated and experimental DRCs show a striking agreement (R^2^ between 0.61 and 0.96, depending on the condition), demonstrating the accuracy of the model in representing the dynamics of ALKi sensitivity under different dosing strategies (Fig. 4f-m). Notably, the model was not calibrated on these data; it was based on the assumption that the DRC evolves from sensitivity to resistance (or the opposite, during resensitization) at a constant rate (Fig. 2). Therefore, this alignment reflects not only the model’s predictive power, but also provides quantitative support to its core hypothesis: DRC evolution follows a reversible and gradual change between sensitivity and addiction/resistance.

### Evolutionary therapies enable the translation of effective treatment breaks

Experiments *in vitro* and *in silico* demonstrated the benefit of high-OTF ITs and the capability of the ELMA model to recapitulate ALCL dynamics under alectinib treatment over 30 days. To apply these findings to clinically-relevant scenarios, therapeutic schedules over longer time scales (1 year) were assessed on sensitive MTK (Fig. 5). To recapitulate clinical practice, we implemented ALKi CT (200nM alectinib) as the base reference, which was compared to two fixed intermittent strategies: an equally spaced IT (eqIT), previously proposed to exploit addiction in ALK+ ALCL (21), and an optimal IT (OIT) obtained by minimization of the simulated cell count (Fig. 5a). Given the availability of a validated biomarker for ALK+ ALCL (34,35), we further compared two personalized treatment strategies (Fig. 5b). The first was AT, where the treatment is given until the cell count drops by at least 50% of the starting pre-treatment viable cell count, and is then restarted whenever 100% cell viability is reached (as described in (41), Fig. 5b). The second is an adaptive schedule based on the rate of change in growth of the tumor (ATr), where treatment switches as soon as an increase in cell viability is observed (Fig. 5b). For both personalized therapeutic approaches, a regular check of viable cell count every 7 days was assumed. Fig. 5a, c show the simulated cell count trajectories and final DRCs (insets) of 100 virtual experiments for each therapeutic schedule. The efficacy of each approach was assessed on the simulated trajectories, defining ‘outgrowth’ as an increase of 4-logs or more from the nadir (Fig. 5d), ‘below detection’ as a drop below 10^-6^ of the initial cell count (Fig. 5d), and ‘extinction’ as a drop below 10^-12^ of the initial cell count.

ATr emerged as a promising schedule for inducing stable remission of ALK+ ALCL, outperforming suboptimal fixed therapies and non-inferior to the numerical optimal dosing found through an exhaustive search (Fig. 5e-f). CT was initially effective, reducing the cell count to below the detection limit in 42% of the trajectories, but subsequent outgrowth occurred in 78% (Fig. 5e). OIT consistently led to better control (77% below detection, 84% outgrowth-free) (Fig. 5e), but its application could be impractical in a clinical setting, as it requires accurate characterization *a priori*. The ATr strategy yielded comparable results (78% below detection, 82% outgrowth-free) without *a priori* characterization (Fig. 5e). Furthermore, analyzing the OTF of the outgrowth-free ATr simulations demonstrated that this schedule algorithmically converges to one with regular short treatment breaks (Fig. 5f). AT showed comparable capability in preventing outgrowth, but by definition cannot lead to stable population decrease (Fig. 5e).

A major clinical issue for ALKi therapy is determining when it is safe to stop treatment without fear of relapse. Our simulations show that extending the ATr and OIT schedules beyond detection maximizes the extinction probability (Fig. 5g-i). The validated model allowed us to assess how extending each therapeutic schedule beyond the detection limit (when achieved) influences the probability of achieving total elimination of the cell population (Fig. 5g). For each schedule, we measured the nadir of each trajectory for extending the therapy (0-9 months beyond detection), showing that CT, OIT, and ATr can lead to a stable reduction in the cell population over time (Fig. 5h). However, while the fraction of simulations reaching extinction plateaued at 20% for CT, both OIT and ATr showed a consistent increase, reaching extinction in the majority of simulations (Fig. 5i).

Notably, the simulations confirmed that not every IT is equally beneficial over 1 year. The eqIT strategy was consistently unsuccessful at promoting extinction and avoiding outgrowth (Fig. 5a, e, h), underlying the importance of personalized treatment strategies in exploiting addiction. This further highlights another major potential benefit of the ATr strategy: its ability to adapt to the evolutionary dynamics of the system to facilitate personalized therapeutic planning. Fig. 5f shows the OTF for each of the tested schedules, demonstrating that ATr that prevent outgrowth invariably adopt a higher OTF in our system. However, while a high OTF is beneficial in our model, this could be subject to *intra-* and *inter-*patient variability. In such situations, an ATr protocol could be used to induce remission, but also to infer the optimal OTF to continue treatment after achieving an initial response, on an individual basis.

In conclusion, the simulations suggest that intermittent strategies that maintain stable remissions exploit addiction rather than maintain sensitivity, as demonstrated by the non-monotonic DRC of ATr and OIT (Fig. 5a and 5c, insets). In principle, both strategies could be successful, and many previously proposed ITs have aimed to maintain sensitivity. However, in the context of ALKi-addicted ALCL, our simulations suggest that capitalizing on its inherent vulnerability is a more effective strategy.

## Discussion

Inclusion of ALKi into ALK+ ALCL treatment presents several challenges: in the front-line setting, adding crizotinib to traditional multi-agent chemotherapy prevented relapses during treatment, but also led to adverse events (17). In addition, while encouraging initial responses have been seen in the R/R setting, relapses upon treatment discontinuation are common, forcing an indefinite extension to treatment that causes chronic side effects and can ultimately lead to resistance (14–16,19,42).

Here, we demonstrate that ALKi-addiction gradually develops alongside resistance in PDX-derived cell lines, making ALK+ ALCL vulnerable to short treatment breaks. Our observations confirmed the vulnerability of ALK+ ALCL to non-continuous dosing in both fully resistant (Fig. 1, Supplementary Fig. S1-2) and mixed resistant-and-sensitive tumor cell populations (Supplementary Fig. S3). Despite the heterogeneity of ALK+ ALCL (43), we and others (20,21) have observed that multiple ALK+ ALCL cell lines subjected to gradually increasing ALKi exposure consistently develop addiction, suggesting a possible common resistance mechanism (Supplementary Fig. S1). Although the frequency of this phenomenon is difficult to estimate in pediatric ALK+ ALCL patients, TKI-addiction has been well described in melanoma treated with BRAF inhibitors (23), and has been connected to oncogene amplification in colorectal cancer (22) and KRAS-mutant lung adenocarcinoma (44).

While the exploitation of addiction through TKI ITs has previously been proposed for ALK+ ALCL (20,21,25) and other malignancies (22,45,46), their relative spacing and length have not been completely characterized. Integrating mathematical modeling and experimental evidence, we demonstrate that the varying effects of different ITs is explained by a mismatch between the dynamics of resistance and resensitization (Fig. 2 and 3). We estimate that ALKi resensitization occurs 4.8 times faster than the development of resistance. Based on this assumption, our mathematical model predicted the benefit of high-OTF intermittent therapies compared to low-OTF therapies and showed an impressive similarity between experimental and simulated ALK+ ALCL cell growth and DRCs over time (Fig. 4).

Fast adaptation times under therapy withdrawal have already been observed with TKIs. Previously reported resensitization times are consistently shorter than resistance induction in ALCL (4-56 days vs 161-264 days) (20) and non-small cell lung carcinoma treated with ALKi (8). Furthermore, chronic myeloid leukemia cell lines addicted to the Abl inhibitor imatinib displayed similar patterns under treatment withdrawal, resuming proliferation in less than 15 days (47). This evidence suggests that TKI-resistant cells adapt much faster to drug absence than to drug presence, the selective pressure that shaped their phenotype.

In general, the benefit of intermittent strategies applied *in vitro* (Fig. 4) and *in silico* (Fig. 5) consistently correlated with non-monotonic DRCs. Short treatment breaks act as ‘tail’ events for addicted ALK+ ALCL cells, making these cells fragile to fluctuations in ALKi exposure. Antifragility is a mathematical concept that connects the impact of second-order effects (i.e., variance) to the convexity of an input-output relationship (in this case, a DRC), and its role in oncology remains largely unexplored (48). This work, among others (8,36), provides additional evidence that the inherent non-linearity of drug response requires the explicit consideration of second-order effects.

Short treatment breaks could therefore improve the clinical management of ALK+ ALCL, but our investigation (Fig. 5) and experience in other malignancies suggests that personalized treatment strategies should be preferred over fixed ITs. A clinical trial (NCT02196181) comparing fixed intermittent (5 weeks on and 3 weeks off the drug) with continuous dosing of BRAF and MEK inhibitors in melanoma patients found no significant differences between the two schedules (26). We suggest that this is because fixed ITs do not account for tumor or patient heterogeneity and evolutionary dynamics that may dictate the best intermittent schedule. Indeed, integrating mathematical modeling with a reliable biomarker has enabled the characterization of such dynamics in prostate cancers, enabling the development of ATs that proved superior to fixed ITs (29). Our simulations suggest that ATs based on tumor burden, which could be measured using peripheral blood quantitative PCR of ALK fusion transcripts (i.e. MRD), might better capitalize on addiction by adapting the schedule to patient-specific evolutionary dynamics (Fig. 5). Crucially, this could facilitate progress towards effective drug holiday spacing, without requiring prior knowledge of possible cell- and/or patient-specific mismatches in resistance and resensitization times.

While AT in solid tumors has traditionally strived for disease containment, our simulations suggest that AT based on the rate of change (ATr) of MRD may result in a stable decrease in tumor burden (Fig. 5). This finding is easily explainable considering that for ALK+ ALCL, addiction develops alongside resistance, so adaptation to a condition (e.g., drug exposure) is a signal of vulnerability to the opposite condition (e.g., treatment break). This finding aligns with previous investigations on the use of the rate of change of tumor burden (24,36), corroborating its value for personalized AT.

We aim to support clinicians and patients in safely moving away from chronic long-term continuous ALKi therapy to reduce treatment burden and side effects, as well as to overcome the problem of relapse after ALKi discontinuation (14,15,19,42). Our simulations suggest that ATr can be exploited to devise the optimal treatment schedule for a patient under observation, which can be extended for a given length of time even when the detection limit has been crossed (Fig. 5). Moreover, continuing ATr beyond detection led to an increasing probability of reaching extinction, corroborating its superiority to CT (Fig. 5). Assessing the clinical feasibility of this approach is beyond the scope of our investigation, but presents an intriguing direction for future studies. If successful, this strategy would tackle two open clinical problems simultaneously: how to optimally deliver ALKi to ALK+ ALCL patients and when to stop treatment.

## Methods

### Cell Culture

MTK and MGS cells (38) were cultured in IMDM (Thermo Fisher Scientific, catalog no, 21980032) supplemented with 20% fetal bovine serum (FBS) (PAN-Biotech, catalog no. P40-37500) and 1% penicillin/streptomycin (P/S) (Thermo Fisher Scientific, catalog no. 21980032). Cells were cultured in a humidified incubator at 37°C/5% CO_2_, and passaged every 2-4 days. All cells were mycoplasma-free and subjected to quarterly in-house testing. Cell identity was confirmed by STR profiling. Unless otherwise stated, one cellular passage is defined as cells reaching confluency (>1×10^6^ cells/mL), being re-seeded at 0.3×10^6^ cells/mL, and then re-growing to confluency.

### Generation of drug-resistant and addicted cell lines

Cells were cultured in media containing ALKi (all from Med Chem Express: crizotinib, catalog no. HY-50878; alectinib, catalog no. HY-13011; brigatinib, catalog no. HY-12857; lorlatinib, catalog no. HY-12215), which was changed every 48-96 hours. The ALKi concentration was increased, after every 5 cellular passages, until concentrations of 325nM crizotinib and 200nM alectinib were reached for the MTK cells (MTK crizA/R and MTK alecA/R), and 300nM brigatinib for the MGS cells (MGS brigA/R), and cells were subsequently maintained in these concentrations. These resistant and addicted cell lines were confirmed to not have ALK mutations (data not shown).

### Generation of dose-response and proliferation curves

Cells (100μl at 0.1x10^6^ cells/mL) were seeded in 96-well plates before incubation with a range of ALKis (crizotinib, alectinib, brigatinib, or lorlatinib; 0.01nM-10μM), or the drug diluent dimethyl sulfoxide (DMSO) (Sigma-Aldrich, catalog no. SHBL2891) (0.1%), for 48 hours at 37°C/5% CO_2_. Cell viability was determined using the Cell Titer-Blue® Cell Viability Assay (Promega, catalog no. G8080), according to the manufacturer’s instructions. The signal at 585/555nm was measured using a SpectraMax i3 plate reader. To avoid the well-known biases of DRC normalization (39), results were converted to growth rate (g, unit 1/hr) using the initial (at seeding density) and final value of the signal at 585/555nm, according to the following equation:

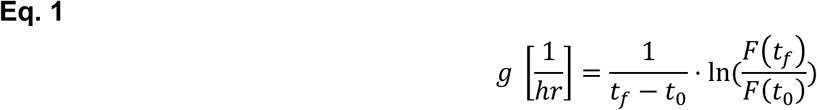

where F corresponds to the fluorescence value (585/555nm), and t_f_ and t_0_ correspond to the final and initial time, respectively.

### Drug administration schedule and co-culture experiments

Cells were seeded in cell culture flasks at 0.3×10^6^ cells/mL, in media containing the relevant ALKi at inhibitory-equivalent concentrations (100nM crizotinib, 10nM brigatinib, 31.6nM alectinib or 1nM lorlatinib) or vehicle (DMSO 0.1%) (Fig. 1i-k and Supplementary Fig. S2, S3). Every 48-96 hours cells were collected by centrifugation at 100xg for 5 minutes and counted following Trypan Blue exclusion. Cells were then seeded into fresh drug- or vehicle-containing media. On reaching confluency (>1×10^6^ cells/mL) or sparsity (<0.3×10^6^ cells/mL), cells were re-seeded at 0.3x10^6^ cells/mL.

## Statistical analysis

Three biological replicates of all experiments were completed in technical triplicate, unless otherwise stated. In all results biological replicates are defined as cell flasks cultured separately for all in vitro experiments. Statistical analysis (t-test, ANOVA with Dunnett, Tukey–Kramer, as defined in figure legends) and visual representation of data were conducted using GraphPad Prism 9-11, R 4.6.1 (ggplot2 4.0.3), or Python (statsmodels 0.15 and matplotlib 3.11).

## Mathematical Model

To simulate the growth of ALCL cells in suspension, we extended an LMA-based mathematical model. This model can simulate DRCs and the evolution of resistance (8,39), but has not been extended to describe the evolution of addiction. The classic form of the LMA model has two compartments, and describes the transition from an undrugged (c1) to a drugged (c2) state:

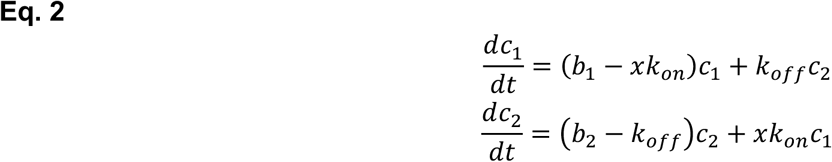

Where x represents the drug concentration, b_1_ represents the growth rate of the untreated cells, and b_2_ the maximum efficacy of the drug. The ratio between k_off_/k_on_ is the EC50 of the DRC. To extend the model to describe a non-monotonic DRC, we assumed a Hill-type, non-linear value of b_1_:

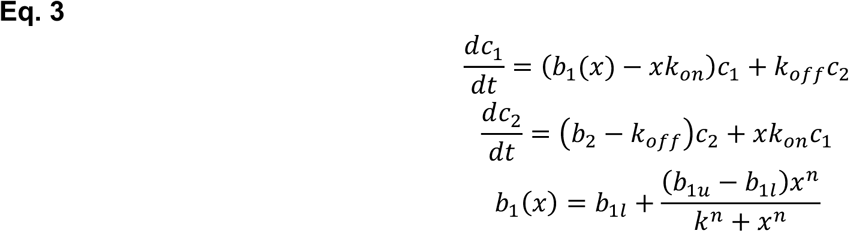

Importantly, the traditional form of the LMA model is a special case of the latter when b_1l_ = b_1u_. Thus, with two different parameter sets we can describe both the sensitive (monotonic) and resistant/addicted (non-monotonic) DRCs.

To take into account the transition between the two DRCs induced by the presence (or lack) of therapy, we assumed that the vector of the model parameters (θ⃗*_S_*) changes following an adaptation variable a(x, t):

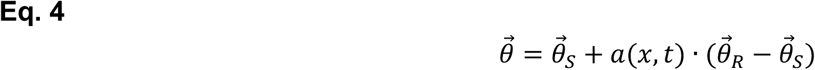

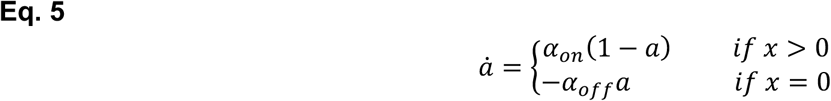

a(x, t) takes into account the phenotypic transition of the ALCL population, with a value of 0 for parental cells (monotonic DRC) and a value of 1 for AR cells (non-monotonic DRC). When the therapy is on (x > 0) a(x, t) asymptotically rises to 1 (AR phenotype), and when the therapy is off (x=0) it asymptotically returns to zero (see Fig. 2d). Thus, the vector of parameters asymptotically changes from the parental values (θ⃗*_S_*) to the AR values (θ⃗*_R_*). The relative speed of these two processes can differ and is regulated by the two parameters α_on_ (speed of resistance induction) and α_off_ (speed of resensitization). The fitted sensitive (superscript S) and resistant (superscript R) value of each parameter is reported in Supplementary Table S1.

### Model identifiability and calibration

The global identifiability of the model was assessed through differential algebra, demonstrating the non-identifiability of k_on_ and k_off_ as separate variables solely using cell count data. Thus, the value of k_off_ was fixed to EC50_A_*k_on_, where EC50_A_ is the experimentally derived EC50 of alectinib for parental MTK cells. Model calibration was conducted through least-squares minimization using Python Scipy (49). We employed a hierarchical fitting strategy, using the sensitive and A/R DRCs to independently fit the ELMA model, and using the dynamics of the growth rate (normalized to parental) in time to fit α_on_ and α_off_. The quality of fit and model prediction were assessed through the coefficient of determination (R^2^) between the experimental and predicted values (e.g. Fig. 4). Best fit values for each parameter are reported in Supplementary Table S1.

### Virtual experiments

To estimate the variance of each parameter, model calibration was conducted separately on each biological replicate to obtain the distribution of each parameter value. When only one replicate was available, we assessed the parameter variability using bootstrapping. According to the biological significance of each parameter, we assumed a normal or lognormal (strictly positive parameters) distribution, allowing random sampling of realistic combination of parameter values for each virtual experiment.

### Simulated therapies

Each simulated therapy employed two alectinib concentrations: 0nM (drug off), or 200nM (drug on). CT employed a constant value of 200nM, while the eqIT therapy regularly switched every week. The OIT strategy was obtained by minimization of the following objective function:

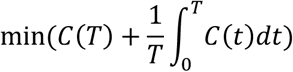

Where C corresponds to the total cell count (c_1_ + c_2_), and T corresponds to the length of the therapy window (1 year). This objective function is therefore designed to minimize both the final and mean cell count over time. Minimization was conducted through brute force (20 points for each axis) across intermittent therapies presenting an initial “addiction inducing” therapy at high dose (between 0 and 365 days), followed by a regular intermittent schedule of t_off_ days and t_on_ days (each between 7 and 60 days). The OIT resulted in approximately 38 days of induction, followed by 7 days off, and 32 days on (OTF: 0.82). The AT protocol followed the one described by (41). Briefly, a lower bound of 50% of the initial tumor burden was set and, when the simulated cell count crossed that threshold, therapy was interrupted until the initial tumor burden was reached. ATr followed a similar concept based on the observed rate of change of the tumor. If under a certain therapeutic condition the tumor burden increased, the therapy was switched. For both, we assumed that tumor burden was checked at a regular frequency of 7 days (25).

## Data availability statement

The data generated in this study are available upon request from the corresponding authors.

## Acknowledgments

FP and JW gratefully acknowledge funding by the National Cancer Institute via the Cancer Systems Biology Consortium (CSBC) U54CA274507, and Moffitt Cancer Center support from the Center of Excellence for Evolutionary Therapy. Further funding was provided by Children’s Cancer and Leukaemia Group Special Named Funds (Annika’s Challenge, Lila’s Pink Bunny Fund, Elliot’s Army, and Little Miss Niamhie B; grant CCLG202418; SDT, JDM, JC, GAAB, and LH), Cancer Research UK Cambridge Centre grants CTRQQR-2021\100012 and C9685/A25117 (LH, SDT, RC), Health Education England (HEE)/NIHR through an Academic Clinical Lectureship (LH), National Institute for Cancer Research Programme EXCELES, ID Project No. LX22NPO5102, funded by the European Union, Next Generation EU (SDT), National Institutes of Health Research, Cambridge Biomedical Research Centre BRC-1215-20014 (SDT) and the European Union Horizon Europe Marie Skłodowska-Curie Actions Doctoral Network ‘FANTOM’ (grant No. 101072735; SDT, GEAR and AD). The views expressed are those of the authors and not necessarily those of the NIHR or the Department of Health and Social Care/NHS.

## Notes

### Competing Interest Statement

The authors have declared no competing interest.

