## Supplementary Tables and Figures for "Exploiting the temporal asymmetry of reversible addiction to suppress kinase inhibitor resistance"

**Supplementary Table S1. Calibrated parameter values and ranges.** The parameters follow the same nomenclature reported in methods. In addition to the best fit value, we report the min-max range obtained by fitting the model to each individual replicate (see Methods). Since we followed a hierarchical fitting strategy, for each parameter we report the data used for calibration. Parameters k and n do not influence the shape of the sensitive DRC ($b_{1u}^S = b_{1l}^S$), and are therefore in common between the sensitive and the A/R DRC.

| | Best Fit | Range (min) | Range (max) | Unit | Calibration data |
| --- | --- | --- | --- | --- | --- |
| $b_{1u}^S$ | 0.036805 | 0.027609 | 0.044926 | 1/hr | MTK DRC (Fig. 2f) |
| $b_{1l}^S$ | 0.036805 | 0.027609 | 0.044926 | 1/hr | MTK DRC (Fig. 2f) |
| $b_2^S$ | -0.01374 | -0.02785 | -0.00074 | 1/hr | MTK DRC (Fig. 2f) |
| $k_{on}^S$ | 0.000826 | 0.000247 | 0.001129 | 1/ (hr·nM) | MTK DRC (Fig. 2f) |
| $b_{1u}^R$ | 0.063802 | 0.041323 | 0.098467 | 1/hr | MTK alecA/R DRC (Fig. 2f) |
| $b_{1l}^R$ | -0.04426 | -0.04921 | -0.03755 | 1/hr | MTK alecA/R DRC (Fig. 2f) |
| $b_2^R$ | -0.04083 | -0.04733 | -0.03557 | 1/hr | MTK alecA/R DRC (Fig. 2f) |
| $k_{on}^R$ | 0.000194 | 0.000122 | 0.000297 | 1/ (hr·nM) | MTK alecA/R DRC (Fig. 2f) |
| k | 27.34112 | 20.75152 | 47.85132 | nM | MTK alecA/R DRC (Fig. 2f) |
| n | 1.13587 | 0.853637 | 1.651099 | adim | MTK alecA/R DRC (Fig. 2f) |
| $\alpha_{on}$ | 0.001027 | 0.000822 | 0.001321 | 1/hr | Growth rate in time (induction, Fig. 2g) |
| $\alpha_{off}$ | 0.00486 | 0.004179 | 0.005934 | 1/hr | Growth rate in time (resensitization, Fig. 2g) |

### Supplementary Figures

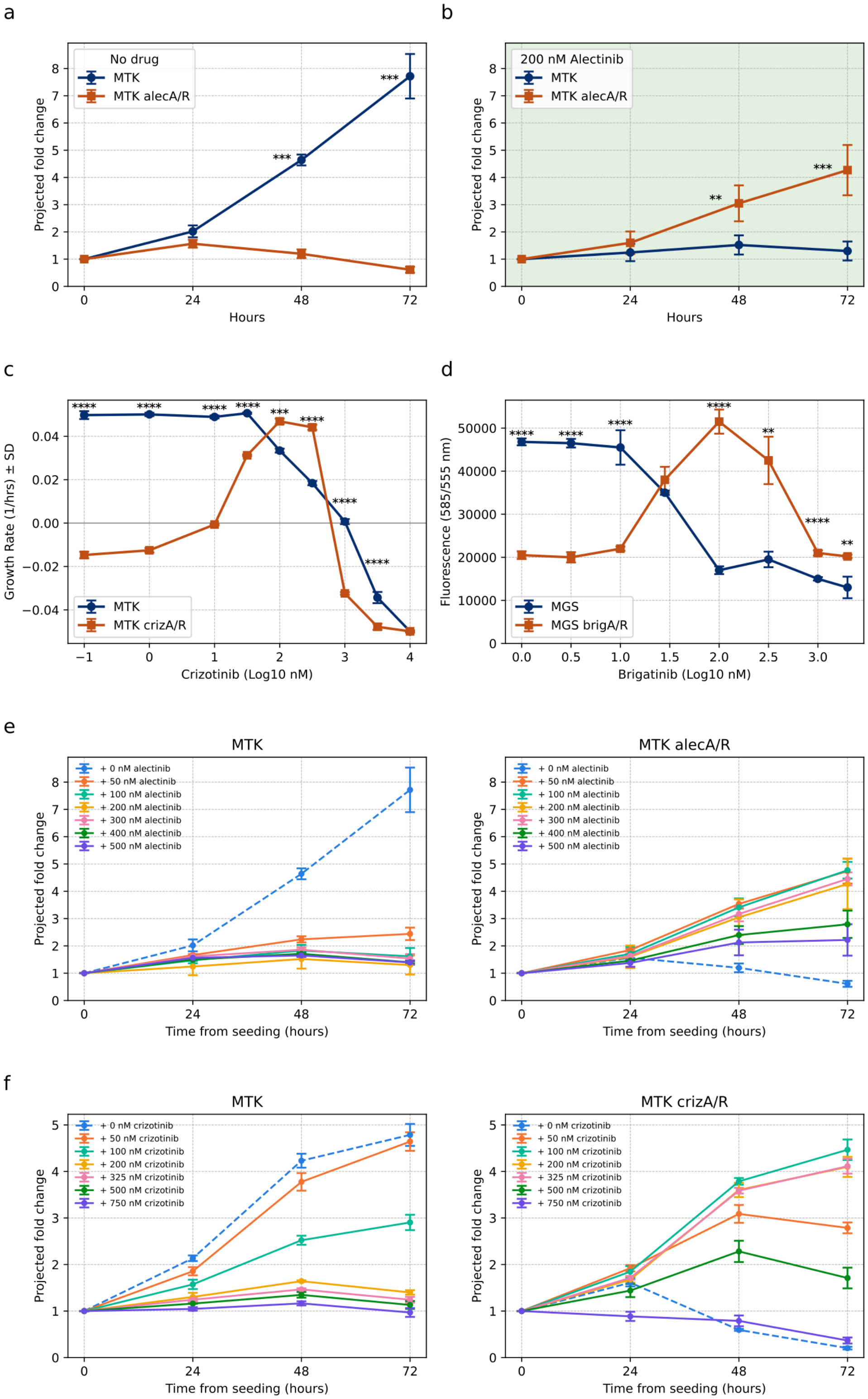


**Supplementary Figure S1. The evolution of resistance and addiction occurs consistently with multiple ALK inhibitors and ALK+ ALCL cell lines. a, b)** Proliferation curves for MTK and MTK alecA/R cells exposed to vehicle (DMSO 0.1%) control (a) or 200nM alectinib (b). **c-d)** DRC for sensitive (MTK (c) or MGS (d)) and ALKi-A/R (to crizotinib (c) and brigatinib (d)) ALCL cell lines. **e-f)** Proliferation curves for MTK and MTK alecA/R (e) or MTK crizA/R (f) cells exposed to 0-500nM alectinib (e) or 0-750nM crizotinib (f). **For a-f:** Cell viability was determined every 24 hours (a, b, e, f) or after 48 hours (c-d) using Cell Titer-Blue® Cell Viability Assay. Data are presented as the mean +/- SD of 3 (a, b, d, e) or 1 (c, f) biological replicate each conducted in technical triplicate. Significance was determined using unpaired Student’s t-tests, with *$p<0.05$, **$p<0.01$, ***$p<0.001$, ****$p<0.0001$.

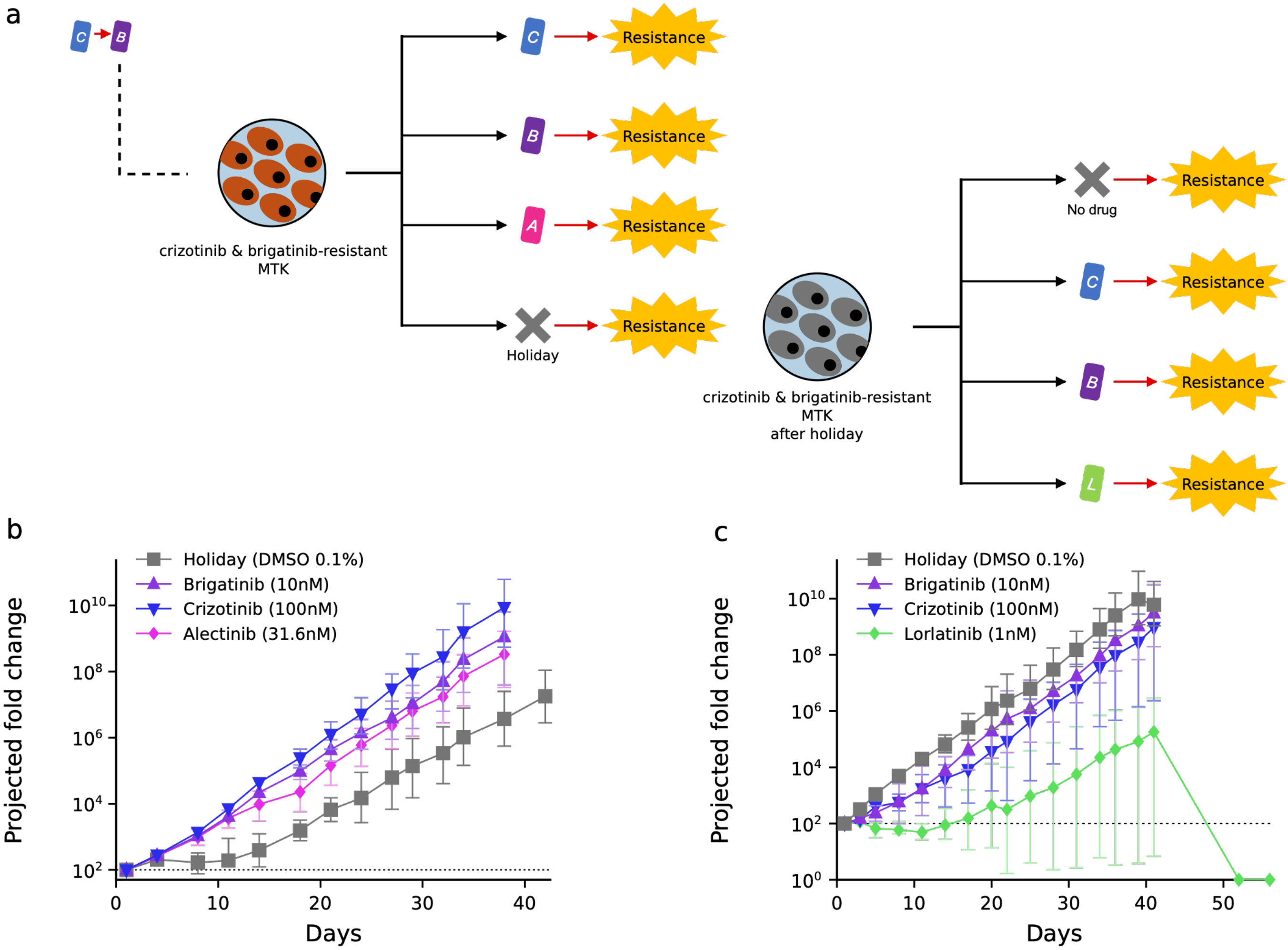


**Supplementary Figure S2. Non-continuous dosing regimens are beneficial for ALKi resistant ALK+ ALCL cells that are addicted to ALKi therapy. a)** Graphical summary of the experiment conducted *in vitro* to assess the efficacy of a non-continuous dosing regimen in ALKi-resistant ALK+ ALCL. Cells were treated with 100nM crizotinib and 10nM brigatinib as sequential monotherapies until resistance had developed to both drugs. Resistant cells were then exposed to a first treatment, which was either 100nM crizotinib, 10nM brigatinib, 31.6nM alectinib or a drug holiday (DMSO 0.1% vehicle control), until resistance developed to each treatment. For the second treatment, the cells that had been under a drug holiday were treated with either an ongoing drug holiday (DMSO 0.1% vehicle control), 100nM crizotinib, 10nM brigatinib or 1nM lorlatinib, until resistance had developed to each treatment. Cell viability was determined every 48-96 hours via cell counting following Trypan Blue exclusion. Cells were then seeded into fresh drug- or vehicle-containing media. On reaching confluency ($>1×10^6$ cells/mL) or sparsity ($<0.3×10^6$ cells/mL), cells were re-seeded at $0.3x10^6$ cells/mL. One cellular passage was defined as cells reaching confluency ($>1×10^6$ cells/mL), being re-seeded at $0.3×10^6$ cells/mL, and then re-growing to confluency. Blue *C* = crizotinib, Purple *B* = brigatinib, Pink *A* = alectinib, Green *L* = lorlatinib. **b-c)** Proliferation curves of MTK cells for treatment 1 (b) and 2 (c) of the experiment described in (**a**). Data are presented as the mean +/- SD of 3 biological replicates (n=3). One lorlatinib replicate never expanded, even after 50 days (points near the x axis in (**c**)).

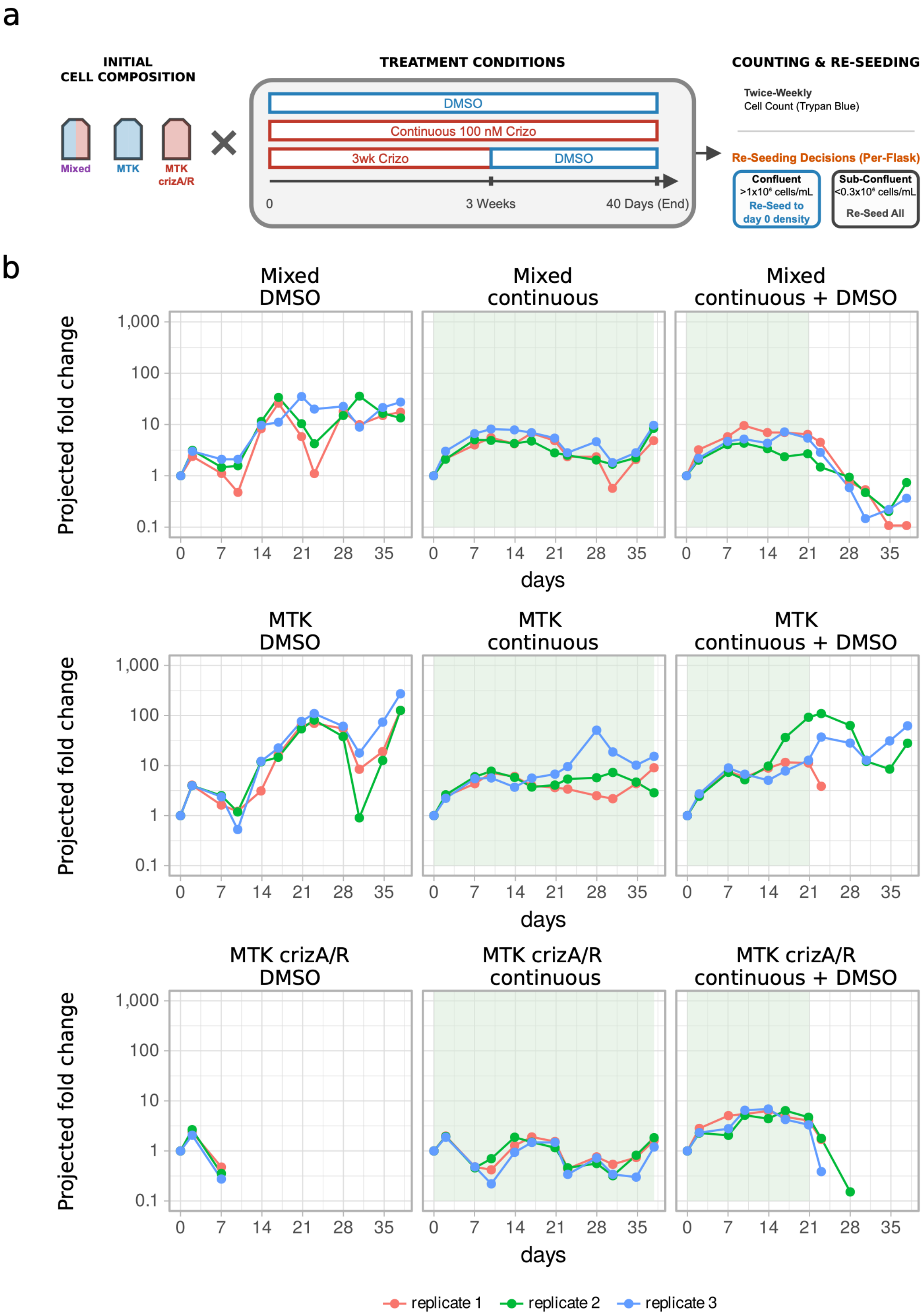


**Supplementary Figure S3. Non-continuous dosing regimens are beneficial for heterogeneous populations. a)** Graphical summary of the experiment conducted *in vitro* to assess the efficacy of a non-continuous dosing regimen in heterogeneous ALCL cell populations. Three cell compositions were tested, 100% sensitive parental MTK cells, 100% MTK crizA/R cells, and parental MTK cells mixed 1:1 with MTK crizA/R cells. For each cell composition, three treatment conditions were tested: continuous vehicle (DMSO 0.1%); continuous crizotinib (100nM); or 100nM crizotinib for 21 days followed by DMSO 0.1% for 19 days. Cell viability was determined every 72-96 hours via counting following Trypan Blue exclusion. Cells were then seeded into fresh vehicle- or drug-containing media. On reaching confluency (>1x$10^6$ cells/mL) or sparsity (<0.3x$10^6$ cells/mL), cells were re-seeded at 0.3x$10^6$ cells/mL (starting concentration). **b)** Proliferation curves of cells for the experiment described in (**a**). Data are presented as individual biological replicates (n=3). Green shaded areas represent time exposed to drug.

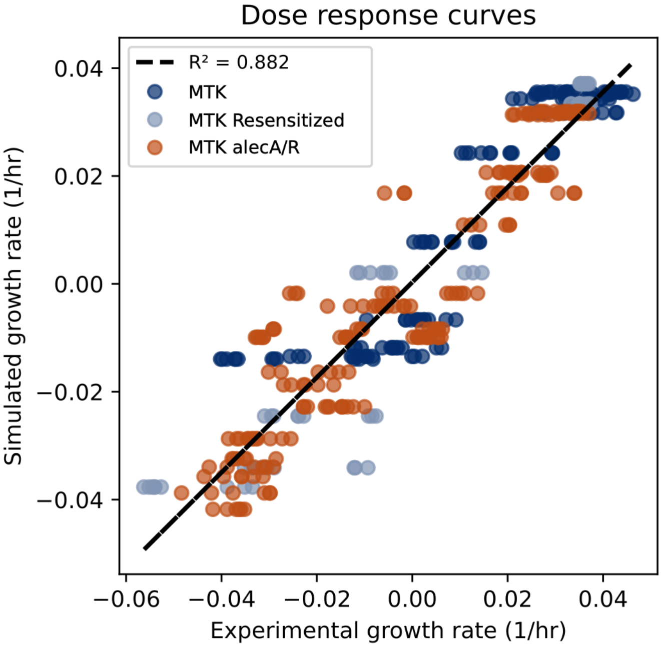


**Supplementary Figure S4. Correlation between experimental and simulated DRCs upon calibration of the ELMA model.** Different colors represent data points from different DRCs (represented as growth rate).

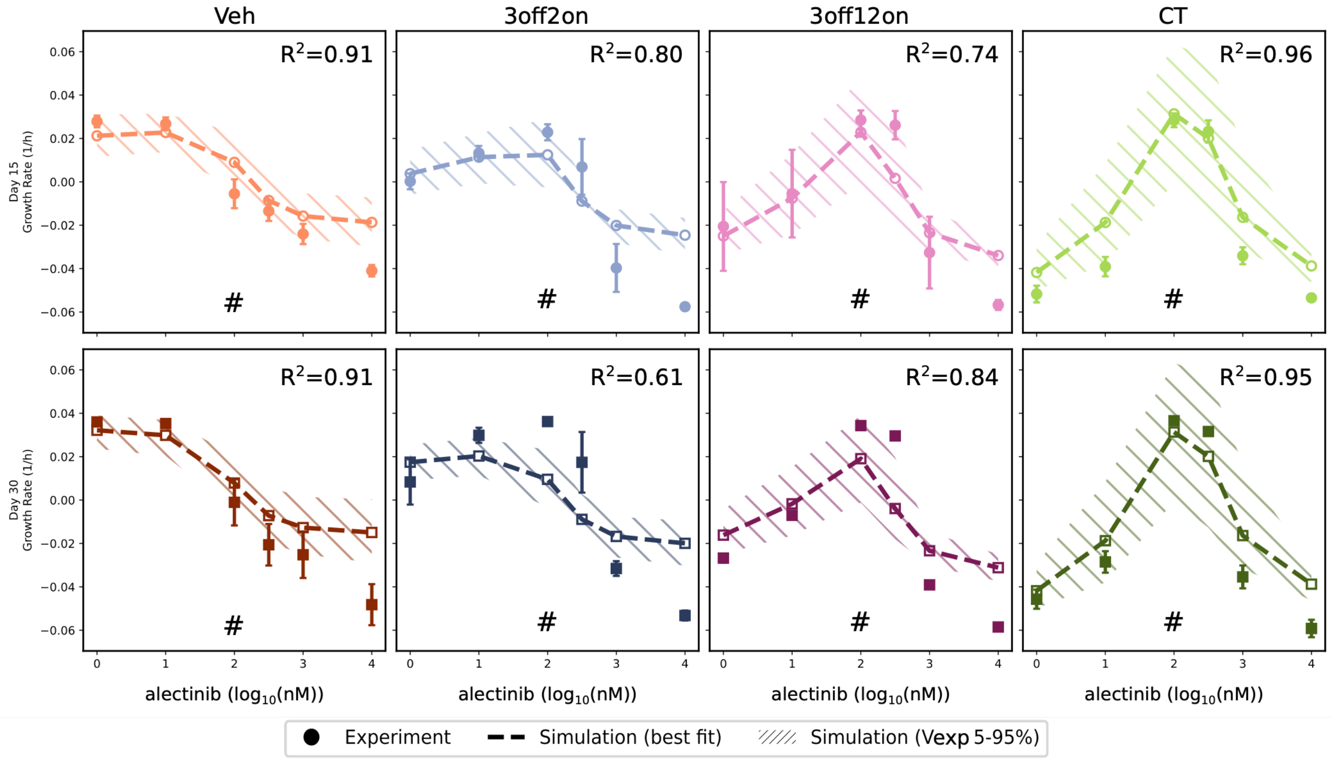


**Supplementary Figure S5. Non-normalized alectinib DRCs for resistant and addicted MTK cells exposed to 4 treatment conditions.** Actual experimental and mathematically predicted alectinib DRCs (reported as growth rate), at days 15 and 30, for MTK alecA/R ALCL cells treated with the 4 conditions described in Fig. 4a: continuous vehicle (Veh), intermittent 3 days vehicle/2 days 200nM alectinib (3off2on), intermittent 3 days vehicle/12 days alectinib (3off/12on), and continuous (CT) 200nM alectinib. For the experimental DRCs, cell viability was determined after 48 hours of incubation with alectinib using Cell Titer-Blue® Cell Viability Assay. Data are presented as the mean +/- SD of 3 biological replicates each conducted in technical triplicate (n=3). The hash (#) indicates that the condition has not been used for calibration.
